# Neurofilament light chain as a biomarker for neurodegeneration in glaucoma

**DOI:** 10.64898/2026.12.09.771534

**Authors:** Kazuya Oikawa, Grace A. Adams, Julie A. Kiland, Odalys Torné, Virginia Mathu, Anjali Rai, Addison Lueck, Andrew Young, Jacob Lindemann, Rachael Wilson, Henrik Zetterberg, Gillian J. McLellan

## Abstract

Glaucoma causes irreversible blindness via retinal ganglion cell degeneration, yet diagnostics miss early disease until clinically detectable structural loss accumulates. Although neurofilament light chain (NfL) release reflects axonal injury, human studies confounded by aging and neurological comorbidities leave this link unresolved. Here, we integrate aqueous humor (AH) and serum NfL assays with *in vivo* phenotyping and histological staging in a spontaneous, comorbidity-free glaucoma model. Both AH and serum NfL rise in mild disease despite preserved axon counts, with AH NfL detecting incipient glaucoma (area under the curve [AUC] 0.95) and outperforming conventional clinical metrics. NfL correlates with axon loss, intraocular pressure, and clinical deficits, while elevated AH/serum ratios and degraded NfL in glaucomatous retina and optic nerve support local release. Combining serum NfL with intraocular pressure yields strong systematic discrimination (AUC 0.90). These findings establish NfL as an early neurodegeneration biomarker for neuroprotection trials while highlighting glaucoma as a potential confounder in neurological biomarker studies.

## Introduction

Glaucoma is a prevalent neurodegenerative disease and a leading cause of irreversible blindness, projected to affect more than 110 million people worldwide by 2040^1^. It is characterized by the progressive degeneration of retinal ganglion cell (RGC) somas and their axons that comprise the optic nerve^2^. Diagnosis and monitoring of glaucoma progression remain major clinical challenges, complicated by the asymptomatic nature, particularly in the early stages, and gradual progression of the disease.

Although intraocular pressure (IOP) is the most consistent modifiable risk factor for the development and progression of the disease^3^, pronounced diurnal and day-to-day fluctuation in IOP limits its reliability as an isolated diagnostic measure^4^. Standard visual field testing likewise fails to detect early disease, as a substantial proportion of RGCs are often irreversibly lost before functional deficits become reproducibly apparent^5,6^. Clinical structural measures, such as thickness of inner retinal layers on optical coherence tomography (OCT), can play a pivotal role in the diagnosis of glaucoma even at pre-perimetric stages, prior to detectable functional deficits on visual field testing, and are widely used to assess disease progression as well as treatment efficacy^7^. However, current structural imaging modalities primarily provide a static snapshot of accumulated, historical damage rather than a dynamic assessment of ongoing neurodegeneration. Consequently, identifying early-stage glaucoma and subtle progression of disease remains inherently difficult, as current imaging techniques lack the sensitivity and specificity to distinguish early-stage pathological changes from normal physiological variability. Thus, there is a critical unmet need for highly sensitive molecular biomarkers reflecting active RGC axonal injury, to facilitate earlier diagnosis and accelerate assessment of therapeutic efficacy.

Neurofilament light chain (NfL) is a neuron-specific cytoskeletal protein that is released into the extracellular interstitial space and is subsequently incorporated into biofluids, including cerebrospinal fluid (CSF) and blood, following axonal injury^8–10^. Accumulating evidence has indicated that NfL is a valuable fluid biomarker for early diagnosis, prediction of disease progression and monitoring therapeutic responses in a wide range of neurodegenerative diseases, including Alzheimer’s disease^11^ and multiple sclerosis^12^. Despite its established utility in other neurodegenerative diseases, the specific diagnostic value of NfL in glaucoma remains incompletely characterized. Previous studies have reported elevated NfL concentrations in aqueous humor (AH) samples from patients with glaucoma compared to those from non-glaucomatous patients with cataracts^13,14^. However, a direct association between these elevated AH NfL levels and the magnitude of glaucomatous neurodegeneration or specific disease stages has not been definitively established. Furthermore, the diagnostic value of circulating NfL levels in glaucoma remains undetermined, due to conflicting data in the literature. While one case-control study reported elevated systemic NfL in glaucoma patient cohorts in association with retinal nerve fiber layer (RNFL) thinning^15^, a more recent study found no significant elevation in circulating NfL in glaucomatous patients after adjusting for systemic confounders such as age and cognitive status^16^. This discrepancy highlights an inherent fundamental limitation of human clinical studies involving modest numbers of patients, as systemic NfL levels are confounded by age-related physiological changes, subclinical neurological comorbidities and co-existing or comorbid ocular and/or systemic conditions^17^. Thus, a direct, unconfounded association between biofluid NfL concentrations and glaucomatous neurodegeneration has yet to be definitively established.

To overcome these inherent limitations of human clinical studies and determine the direct signal of biofluid NfL in glaucoma, we studied a highly translationally relevant, inherited feline model of primary glaucoma caused by a spontaneous mutation in *LTBP2*^18^. Genetic variants in *LTBP2* are causative for congenital glaucoma and are also associated with juvenile- and adult-onset forms of glaucoma in humans^19–21^. Critically, this large animal model recapitulates key anatomical and pathophysiological hallmarks of human glaucomas including elevated IOP with accentuated fluctuations caused by impaired aqueous outflow^22–24^, progressive RGC soma and axon loss^25^, optic nerve head cupping with collagenous lamina cribrosa remodeling as well as corresponding visual function deficits^26,27^. This spontaneous animal model provides a unique opportunity to investigate glaucoma pathology driven by a single disease etiology under controlled laboratory conditions, thereby minimizing the confounding variables universally present in human studies.

Here, we integrate ultrasensitive AH and serum NfL assays with *in vivo* clinical phenotyping data, histology-based disease staging, and immunolabeling of degraded neurofilaments in this translationally relevant large animal model. We demonstrate that both AH and serum NfL are elevated significantly in mild subclinical glaucoma prior to reductions in histological optic nerve axon count or OCT RNFL thinning, with AH NfL outperforming conventional clinical metrics and a minimally invasive combination of serum NfL and single-timepoint IOP achieving strong systematic discrimination. Furthermore, we localize degraded NfL directly to the glaucomatous RNFL and optic nerve, establishing biofluid NfL as a sensitive, biologically validated indicator of early glaucomatous axonal breakdown and highlighting glaucoma as a potential confounder in systemic neurological biomarker studies.

## Results

### Serum and AH NfL levels are elevated in cats with primary glaucoma

To evaluate the potential of NfL as a fluid biomarker for glaucoma, we first compared serum and AH NfL concentrations between glaucomatous and normal cats. Serum NfL concentrations were significantly higher in glaucomatous cats (median: 18.4 pg/mL [95% CI: 15.0–25.9]) compared with normal controls (8.77 pg/mL [5.38–16.0]; *P* = 0.0001; Fig. 1a). AH NfL concentrations were below the assay lower limit of detection (LLOD; 0.062 pg/mL) in 10 of 14 normal cats (71.4%) compared with only 1 of 44 glaucomatous cats (2.3%; Fisher’s exact test, *P* < 0.0001). Including all samples with concentrations below the LLOD imputed as LLOD/√2 (0.044 pg/mL), AH NfL concentrations were significantly higher in cats with glaucoma (10.5 pg/mL [5.26–23.8]) compared with normal controls (0.044 pg/mL [0.044–0.22], *P* < 0.0001; Fig. 1b). Next, we sought to assess the relationship between AH and serum NfL levels. There was a significant, moderate positive association between log_10_-transformed serum and AH NfL (*r* = 0.54, R^2^ = 0.29, *P* < 0.0001; Fig. 1c). We further evaluated paired AH-to-serum NfL ratios to determine whether elevated AH NfL reflects local intraocular accumulation rather than passive influx via a possibly disrupted blood-aqueous barrier in glaucoma. AH/serum NfL ratio was approximately 80-fold higher in glaucomatous cats (median: 0.63 [95% CI: 0.34–1.02]) than in normal controls (0.008 [0.004– 0.020]; *P* < 0.0001; Fig. 1d). Notably, AH NfL concentration was higher than paired serum NfL (ratio > 1.0) in 16 of 44 glaucomatous cats (36.4%, reaching up to 101.3-fold) and 0 of 14 normal controls (0%; Fisher’s exact test, *P* = 0.0063), strongly supporting local intraocular NfL release.

**Figure 1.**
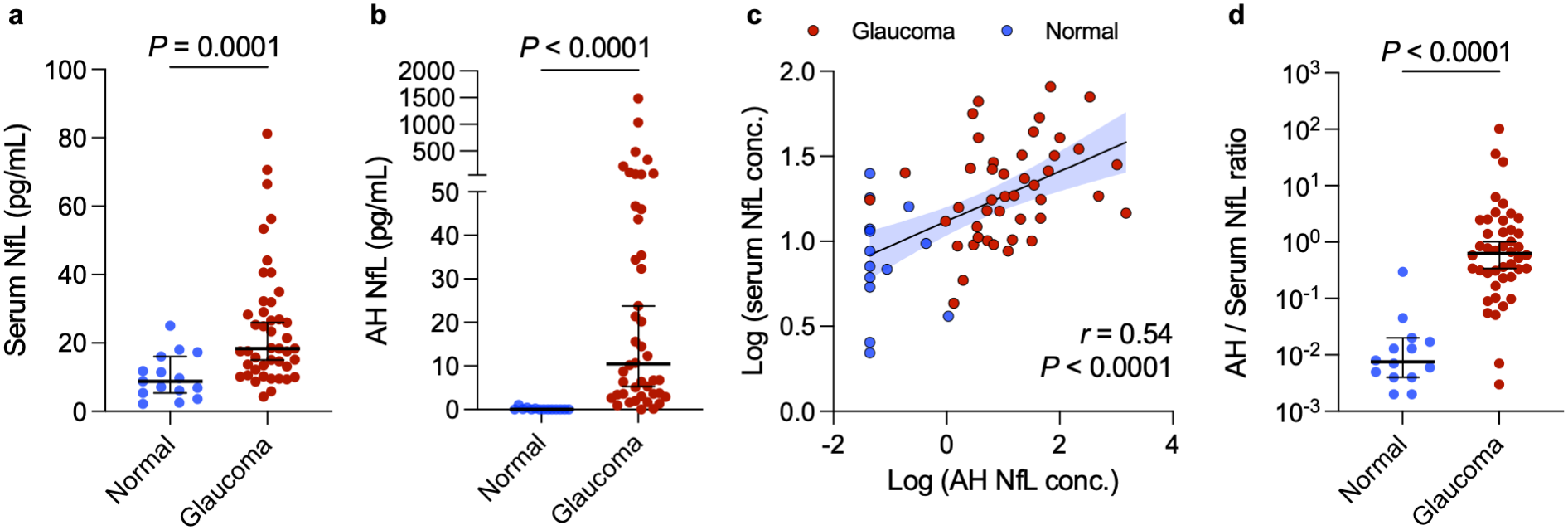
Elevated serum and aqueous humor NfL levels in cats with primary glaucoma. **a** Serum NfL concentrations were significantly higher in cats with primary glaucoma (n = 44) than in age-matched normal controls (n = 15; *P* = 0.0001). **b** Aqueous humor (AH) NfL concentrations were markedly elevated in glaucomatous eyes (n = 44) compared with normal controls (n = 14; *P* < 0.0001). **c** Correlation between log_10_-transformed serum and AH NfL concentrations across paired samples (n = 58: 14 normal, 44 glaucoma; two-sided Pearson’s *r* = 0.54, R^2^ = 0.29, *P* < 0.0001). The solid black line indicates the linear regression fit, and the blue shaded region depicts the 95% CI. **d** AH-to-serum NfL ratios were significantly elevated in glaucomatous cats (n = 44) compared with normal controls (n = 14; *P* < 0.0001). In a, b, and d, horizontal bars and error bars denote median and 95% CI; groups were compared using two-sided Mann–Whitney U tests. Across a–d, each data point represents an individual cat (one eye per animal for AH samples).

### NfL concentrations correlate with histological disease severity of glaucoma

Given that both serum and AH NfL concentrations were significantly elevated in the glaucoma cohort, we next sought to determine whether these biomarker levels correlate with advancing stages of the disease. Semi-thin transverse sections of orbital optic nerves were evaluated under light microscopy by a masked observer and stratified by the proportion of histologically detectable degenerating axons into mild (MLD; less than 10%), moderate (MOD; 10% to less than 50%), and severe (SEV; 50% or more) damage (Fig. 2a). As expected, quantitative optic nerve axon counts corroborated this histological staging, showing substantially lower axon counts in glaucomatous eyes relative to normal, with the magnitude of axonal loss increasing (axon counts decreasing) across progressively advanced disease stages (Fig. 2b). Specifically, orbital optic nerves graded as MOD and SEV had significantly lower axon counts than normal control and MLD nerves (both *P* < 0.0001; Fig. 2b), whereas axon counts in MLD nerves did not differ significantly from controls. In contrast, as depicted in Fig. 2c, d, both serum and AH NfL concentrations were significantly elevated in the MLD group and in the advanced disease stages compared with normal controls (*P* < 0.05), with concentrations increasing overall across worsening histological severity. Consistent with this disease severity stratification, both serum (*r* = −0.41, *P* = 0.0013; Fig. 2e) and AH (*r* = −0.63, *P* < 0.0001; Fig. 2f) NfL concentrations demonstrated a significant, negative correlation with optic nerve axon count. Together, these results support a direct association between biofluid NfL levels and the extent of structural neurodegeneration in the optic nerve, supporting their potential utility as quantitative indicators of disease severity in glaucoma.

**Figure 2.**
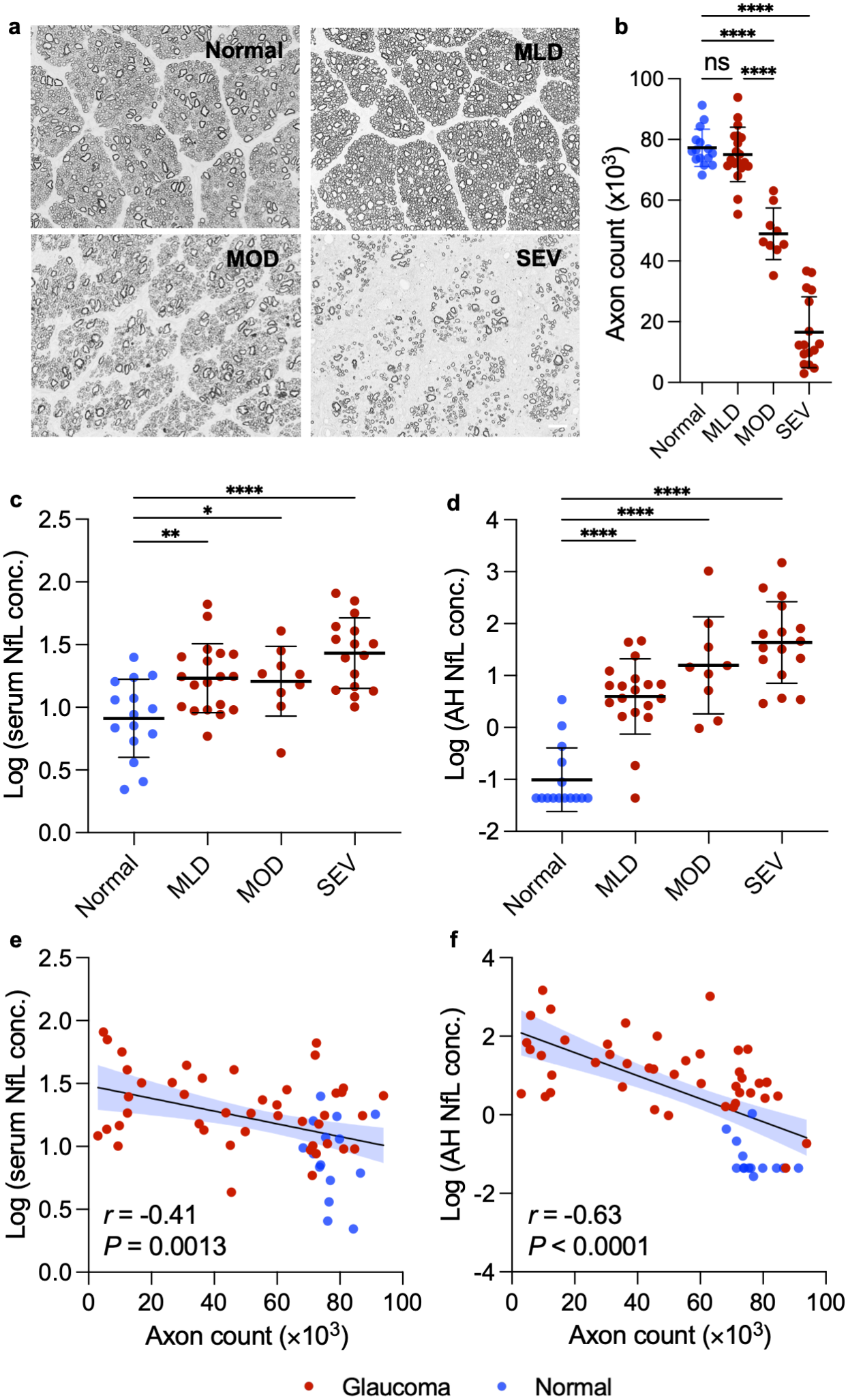
Serum and AH NfL concentrations correlate with histological glaucoma severity. **a** Representative light photomicrographs of *p*-phenylenediamine-stained feline optic nerve cross-sections illustrating age-matched normal control, mild (MLD), moderate (MOD), and severe (SEV) glaucomatous axonal degeneration (scale bar, 20 µm). **b** Optic nerve axon counts were significantly lower in the MOD (n = 9) and SEV (n = 16) glaucoma groups compared with normal control (n = 15) and MLD (n = 19) groups. **c, d** Log_10_-transformed serum NfL (c; n = 15 normal, 19 MLD, 9 MOD and 16 SEV) and AH NfL (d; n = 14 normal, 19 MLD, 9 MOD and 16 SEV) concentrations were significantly elevated across all glaucoma severity groups compared with normal controls. **e, f** Both log_10_-transformed serum NfL (e; n = 59, two-sided Pearson’s *r* = −0.41, *P* = 0.0013) and AH NfL (f; n = 58, two-sided Pearson’s *r* = −0.63, *P* < 0.0001) concentrations demonstrated significant negative correlations with total optic nerve axon count. Across b - f, each data point represents an individual cat (one eye per animal). In b - d, horizontal bars and error bars denote mean ± SD; groups were compared using one-way ANOVA with Holm–Šídák’s post hoc test (ns, not significant; \**P* < 0.05, \*\**P* < 0.01, \*\*\**P* < 0.001, \*\*\*\**P* < 0.0001). In e, f, solid black lines indicate linear regression fits, and blue shaded regions depict 95% CI.

### Serum and AH NfL levels are associated with *in vivo* clinical disease metrics

To further evaluate the clinical relevance of biofluid NfL, we investigated its associations with established *in vivo* ophthalmic metrics, including IOP metrics (single pre-sampling IOP and 4-week mean and maximal IOP), structural imaging (OCT-derived RNFL thickness), and visual evoked potentials (VEPs). As summarized in Table 1, glaucomatous cats exhibited significantly higher single pre-sampling IOP (*P* = 0.0092) as well as 4-week mean and maximal IOP values compared with age-matched normal controls (*P* < 0.0001 for both). Eyes with glaucoma also demonstrated significant *in vivo* structural and functional deficits, characterized by lower RNFL thickness (*P* = 0.0225) and diminished VEP P2 amplitude (*P* = 0.0198) relative to controls, whereas VEP P2 latency did not differ significantly between groups (*P* = 0.77). Prior to exploring associations between clinical metrics and NfL, we validated that OCT RNFL thickness serves as a reliable *in vivo* surrogate marker for structural glaucomatous damage in this feline cohort. There was a strong positive linear correlation between *in vivo* RNFL thickness and *ex vivo* histological axon counts (Pearson’s *r* = 0.86, R^2^ = 0.74, *P* < 0.0001; Supplementary Fig. 1). We next examined associations between these *in vivo* clinical metrics and biofluid NfL concentrations (Table 2). Overall, weak to moderate associations were identified between NfL levels and various clinical parameters. Notably, 4-week maximal IOP exhibited the strongest positive correlation with AH NfL of all subjects (*r_s_* = 0.69, *P* < 0.0001) and glaucoma only subjects (*r_s_* = 0.48, *P* = 0.0009). 4-week mean IOP showed a similar association with AH NfL (all subjects: *r_s_* = 0.65, *P* < 0.0001; glaucoma only: *r_s_* = 0.47, *P* = 0.0013), and single pre-sampling IOP also correlated positively with AH NfL across all subjects (*r_s_* = 0.35, *P* = 0.0064). Serum NfL also correlated positively with 4-week maximal IOP across all subjects (*r_s_* = 0.30, *P* = 0.0191). Structurally, OCT RNFL thickness was inversely correlated with both AH NfL (*r_s_* = −0.52, *P* < 0.0001) and serum NfL (*r_s_* = −0.33, *P* = 0.0113) across all subjects and remained significantly correlated with AH NfL within glaucomatous cats (*r_s_* = −0.46, *P* = 0.0015), whereas the within-glaucoma correlation between serum NfL and RNFL thickness did not reach statistical significance (*r_s_* = −0.27, *P* = 0.0770). Functionally, VEPs showed significant associations with serum NfL, including a negative correlation with P2 amplitude (*r_s_* = −0.36, *P* = 0.0131) across all subjects, and both serum NfL (*r_s_* = 0.35, *P* = 0.0317) and AH NfL (*r_s_* = 0.33, *P* = 0.0466) correlated positively with prolonged VEP P2 latency within glaucomatous cats. Together, these findings demonstrate that serum and AH NfL concentrations are associated with established *in vivo* clinical indicators of glaucomatous neurodegeneration.

**Table 1.** Summary of *in vivo* clinical ophthalmic metrics in normal and glaucomatous cats. Data are presented as median (interquartile range, IQR) for normal control (n = 15) and glaucomatous cats (n = 44; one eye per animal). VEP recordings were available for n = 11 normal controls and n = 37 glaucomatous cats. Continuous variables were compared using two-sided Mann–Whitney U tests. Exact *P* values are shown; values below 0.0001 are reported as < 0.0001, and statistically significant *P* values (*P* < 0.05) are shown in bold. IOP, intraocular pressure; OCT, optical coherence tomography; RNFL, retinal nerve fiber layer; VEP P2, second positive component of the visual evoked potential.

| **Clinical metrics** | **Normal** | **Glaucoma** | ***P* value** |
|---|---|---|---|
| Single pre-sampling IOP (mmHg) | 20.0 (18.2–25.6) | 38.3 (22.4–51.6) | **0.0092** |
| 4-week mean IOP (mmHg) | 16.5 (15.5–19.5) | 30.1 (25.6–43.7) | **<0.0001** |
| 4-week maximal IOP (mmHg) | 21.8 (19.4–28.6) | 43.8 (35.6–61.0) | **<0.0001** |
| OCT RNFL thickness (µm) | 64.0 (63.0–64.9) | 53.8 (42.9–65.1) | **0.0225** |
| VEP P2 amplitude (µV) | 6.25 (5.17–9.28) | 3.40 (1.76–6.56) | **0.0198** |
| VEP P2 latency (ms) | 60.6 (56.6–72.5) | 57.3 (53.8–77.6) | 0.77 |

**Table 2.** Correlations between biofluid NfL concentrations and *in vivo* clinical ophthalmic metrics. Two-sided Spearman’s rank correlation coefficient (*r_s_*), 95% confidence interval (CI; Zar’s approximation), and exact P value; values below 0.0001 are reported as < 0.0001, and statistically significant *P* values (*P* < 0.05) are shown in bold. Sample sizes (one eye per animal): All subjects, n = 59 (serum NfL) or n = 58 (AH NfL) for IOP and OCT RNFL thickness and n = 48 for VEP metrics; Glaucoma only, n = 44 for IOP and OCT RNFL thickness (both serum and AH NfL), and n = 37 for VEP metrics. AH, aqueous humor; CI, confidence interval; IOP, intraocular pressure; NfL, neurofilament light chain; OCT, optical coherence tomography; RNFL, retinal nerve fiber layer; VEP, visual evoked potential.

| **Parameter** | **Serum NfL** |  | **AH NfL** |  |
|  | **Spearman's *r<sub>s</sub>* (95% CI)** | ***P* value** | **Spearman's *r<sub>s</sub>* (95% CI)** | ***P* value** |
|---|---|---|---|---|
| **All subjects** |  |  |  |  |
| Single pre-sampling IOP (mmHg) | 0.13 (−0.14 to 0.38) | 0.3197 | 0.35 (0.10 to 0.57) | **0.0064** |
| 4-week mean IOP (mmHg) | 0.24 (−0.02 to 0.47) | 0.0669 | 0.65 (0.46 to 0.78) | **< 0.0001** |
| 4-week maximal IOP (mmHg) | 0.30 (0.04 to 0.53) | **0.0191** | 0.69 (0.52 to 0.81) | **< 0.0001** |
| OCT RNFL thickness (µm) | −0.33 (−0.54 to −0.07) | **0.0113** | −0.52 (−0.69 to −0.30) | **< 0.0001** |
| VEP P2 amplitude (µV) | −0.36 (−0.59 to −0.07) | **0.0131** | −0.23 (−0.49 to 0.07) | 0.1225 |
| VEP P2 latency (ms) | 0.24 (−0.06 to 0.49) | 0.1058 | 0.21 (−0.09 to 0.47) | 0.1578 |
| **Glaucoma only** |  |  |  |  |
| Single pre-sampling IOP (mmHg) | 0.00 (−0.30 to 0.31) | 0.9833 | 0.17 (−0.15 to 0.45) | 0.2814 |
| 4-week mean IOP (mmHg) | −0.10 (−0.40 to 0.21) | 0.5091 | 0.47 (0.19 to 0.68) | **0.0013** |
| 4-week maximal IOP (mmHg) | −0.04 (−0.34 to 0.27) | 0.7803 | 0.48 (0.21 to 0.69) | **0.0009** |
| OCT RNFL thickness (µm) | −0.27 (−0.53 to 0.04) | 0.0770 | −0.46 (−0.67 to −0.18) | **0.0015** |
| VEP P2 amplitude (µV) | −0.22 (−0.52 to 0.12) | 0.1835 | −0.03 (−0.36 to 0.31) | 0.8815 |
| VEP P2 latency (ms) | 0.35 (0.02 to 0.61) | **0.0317** | 0.33 (0.00 to 0.60) | **0.0466** |

### AH NfL outperforms single clinical metrics and combining serum NfL with IOP enhances disease detection

To explore the diagnostic performance of AH and serum NfL as biomarkers for glaucoma, receiver operating characteristic (ROC) curve analyses were performed across the cohort (Table 3). The overall diagnostic performance of AH NfL was excellent, with an area under the curve (AUC) of 0.98 (*P* < 0.0001; Fig. 3a). The performance of serum NfL was good, with an AUC of 0.82 (*P* = 0.0003; Fig. 3b). Conventional clinical metrics obtained immediately prior to sample collection showed more modest, though statistically significant, discrimination: single pre-sampling IOP (an awake IOP measurement taken immediately prior to anesthesia and sample collection) yielded an AUC of 0.73 (*P* = 0.0092; Fig. 3c), and OCT RNFL thickness measurements yielded an AUC of 0.70 (*P* = 0.0225; Fig. 3d). In pairwise comparisons, AH NfL significantly outperformed serum NfL (*P* = 0.0241), single pre-sampling IOP (*P* < 0.0001), and OCT RNFL thickness (*P* < 0.0001; two-sided DeLong’s test), establishing AH NfL as the most accurate standalone biomarker in this cohort.

**Figure 3.**
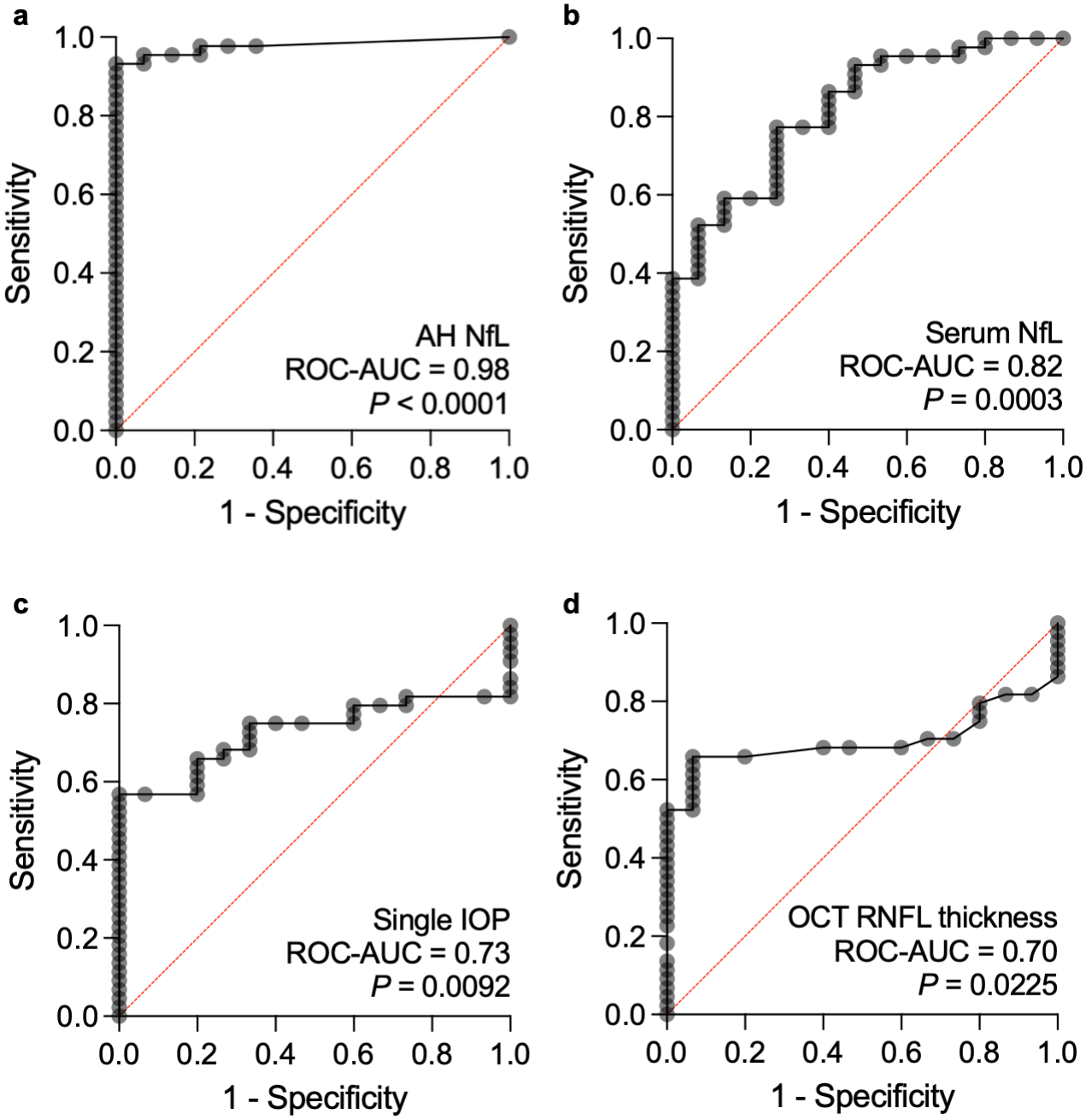
Diagnostic performance of AH and serum NfL in primary glaucoma a-d. Receiver operating characteristic (ROC) curves evaluating the ability of aqueous humor (AH) NfL (**a**; AUC = 0.98, 95% CI 0.95–1.00, *P* < 0.0001), serum NfL (**b**; AUC = 0.82, 95% CI 0.70–0.94, *P* = 0.0003), single pre-sampling IOP (**c**; AUC = 0.73, 95% CI 0.60–0.85, *P* = 0.0092), and optical coherence tomography (OCT)-derived retinal nerve fiber layer (RNFL) thickness (**d**; AUC = 0.70, 95% CI 0.57–0.83, *P* = 0.0225) to distinguish glaucomatous cats from age-matched normal controls. Diagonal dashed lines indicate the line of no discrimination (AUC = 0.50). AUC standard errors and 95% CIs were estimated using DeLong’s non-parametric method, and two-sided Mann-Whitney U test evaluated the null hypothesis that AUC = 0.50. Exact P values are reported; values below 0.0001 are shown as *P* < 0.0001. Sample sizes (one eye per animal): n = 14 normal and 44 glaucoma (a); n = 15 normal and 44 glaucoma (b-d).

**Table 3.** Diagnostic performance of individual and combined parameters for discriminating glaucoma from normal subjects. ^a^Two-sided *P* values calculated using the Mann–Whitney U test against the null hypothesis (AUC = 0.50); values below 0.0001 are reported as < 0.0001. All 95% CIs were estimated using DeLong’s non-parametric method. ^b^Pairwise AUC comparisons against serum NfL and AH NfL performed using a two-sided DeLong’s test on matched complete-case samples (*n* = 59 for comparisons vs. Serum NfL; n = 58 for comparisons vs. AH NfL). Sample sizes (one eye per animal): AH NfL, n = 44 glaucomatous and n = 14 normal controls; Serum NfL, single pre-sampling IOP, OCT RNFL thickness, and all combined models, n = 44 glaucomatous and n = 15 normal controls. AH, aqueous humor; AUC, area under the receiver operating characteristic curve; CI, confidence interval; IOP, intraocular pressure; NfL, neurofilament light chain; OCT, optical coherence tomography; RNFL, retinal nerve fiber layer.

| **Parameter / Model** | **Diagnostic discrimination** |  | **DeLong *P*<sup>b</sup>** |  |
|  | **AUC (95% CI)** | ***P* value<sup>a</sup>** | **vs. Serum NfL** | **vs. AH NfL** |
|---|---|---|---|---|
| **Individual parameters** |  |  |  |  |
| AH NfL | 0.98 (0.95–1.00) | <0.0001 | 0.0241 | — |
| Serum NfL | 0.82 (0.70–0.94) | 0.0003 | — | 0.0241 |
| Single pre-sampling IOP | 0.73 (0.60–0.85) | 0.0092 | 0.3221 | <0.0001 |
| OCT RNFL thickness | 0.70 (0.57–0.83) | 0.0225 | 0.1695 | <0.0001 |
| **Combined models (Firth logistic regression)** |  |  |  |  |
| Serum NfL + Single pre-sampling IOP | 0.90 (0.83–0.98) | <0.0001 | 0.0366 | 0.1173 |
| Serum NfL + OCT RNFL thickness | 0.84 (0.73–0.95) | <0.0001 | 0.3165 | 0.0297 |
| OCT RNFL thickness + Single pre-sampling IOP | 0.72 (0.59–0.85) | 0.0119 | 0.2848 | <0.0001 |
| Serum NfL + OCT RNFL thickness + Single pre-sampling IOP | 0.91 (0.83–0.98) | <0.0001 | 0.0378 | 0.1149 |

As AH sampling is considered more invasive than blood collection, we next tested whether integrating circulating serum NfL with standard clinical metrics obtained at a single time point could further enhance minimally invasive detection of glaucomatous neurodegeneration. Using Firth penalized logistic regression, we evaluated several combined diagnostic models (Table 3). As individual predictors, serum NfL (AUC = 0.82) showed numerically higher discrimination than both single pre-sampling IOP (AUC = 0.73) and OCT RNFL thickness (AUC = 0.70), although pairwise differences among these individual metrics did not reach statistical significance (DeLong’s test, *P* = 0.3221 vs. single pre-sampling IOP; *P* = 0.1695 vs. RNFL thickness; *P* = 0.7469 for single pre-sampling IOP vs. RNFL thickness). A multivariable model combining serum NfL and single pre-sampling IOP achieved strong diagnostic accuracy (AUC = 0.90, 95% CI: 0.83–0.98, *P* < 0.0001), significantly outperforming serum NfL alone (*P* = 0.0366), single pre-sampling IOP alone (*P* = 0.0035), and the combination of traditional clinical metrics (OCT RNFL thickness plus single pre-sampling IOP [AUC = 0.72; *P* = 0.0037]), while providing accuracy statistically comparable to AH NfL (*P* = 0.1173). In contrast, combining serum NfL with OCT RNFL thickness yielded a more modest, non-significant gain over serum NfL alone (AUC = 0.84, *P* = 0.3165) and remained significantly inferior to AH NfL (*P* = 0.0297). Furthermore, adding OCT RNFL thickness to the combined model of serum NfL and single pre-sampling IOP yielded negligible additional diagnostic benefit (AUC = 0.91; *P* = 0.5667 vs. the two-variable model), indicating that RNFL thickness provides largely redundant diagnostic information when circulating NfL and single pre-sampling IOP are combined. Collectively, these findings demonstrate that combining systemic NfL with a single pre-sampling IOP measurement substantially improves minimally invasive detection of glaucoma.

### AH NfL detects incipient glaucomatous neurodegeneration earlier than conventional clinical, functional, and histological metrics

To determine the diagnostic utility of serum and AH NfL concentrations across different disease stages, we performed ROC analyses stratified by the severity of histological optic nerve damage (Fig. 4a-c and Table 4). AH NfL exhibited consistently high discriminative accuracy across all stages, yielding AUCs of 0.95, 0.99, and 1.00 for MLD, MOD, and SEV stages of glaucoma, respectively, whereas serum NfL achieved AUCs of 0.76, 0.79, and 0.90 across the corresponding stages (Fig. 4a-c and Table 4). Notably, the diagnostic advantage of AH NfL was most pronounced in the MLD stage (defined by less than 10% histologically identifiable axonal degeneration), where conventional clinical metrics and functional metrics obtained at a single time point (OCT RNFL thickness, single pre-sampling IOP and VEP P2 amplitude) as well as histological optic nerve axon count failed to discriminate glaucomatous eyes from normal controls (all *P* > 0.15; Table 4). In these MLD eyes, AH NfL (AUC = 0.95) significantly outperformed OCT RNFL thickness (*P* < 0.0001), single pre-sampling IOP (*P* < 0.0001), VEP P2 amplitude (*P* = 0.0279), and histological axon count (*P* < 0.0001, two-sided DeLong’s test), while achieving discriminative accuracy numerically higher than, yet statistically comparable to, longitudinal 4-week mean (AUC = 0.85; *P* = 0.2207) and maximal IOP (AUC = 0.91; *P* = 0.3769) derived from repeated measurements prior to sampling. Serum NfL also significantly discriminated MLD eyes from normal controls (AUC = 0.76, *P* = 0.0093; Fig. 4a and Table 4). As cumulative structural damage increased in MOD and SEV glaucoma, OCT RNFL thickness, single pre-sampling IOP measurement, and histological axon count improved substantially, reaching or approaching ceiling discriminative performance by the SEV stage, whereas VEP P2 amplitude discriminated only SEV eyes (AUC = 0.89, *P* = 0.0015) and VEP P2 latency did not discriminate at any stage (all P > 0.41; Table 4). Together, these stage-stratified analyses highlight the superior sensitivity of biofluid NfL, particularly AH NfL, for detecting incipient, subclinical glaucomatous neurodegeneration prior to clinically detectable structural loss.

**Figure 4.**
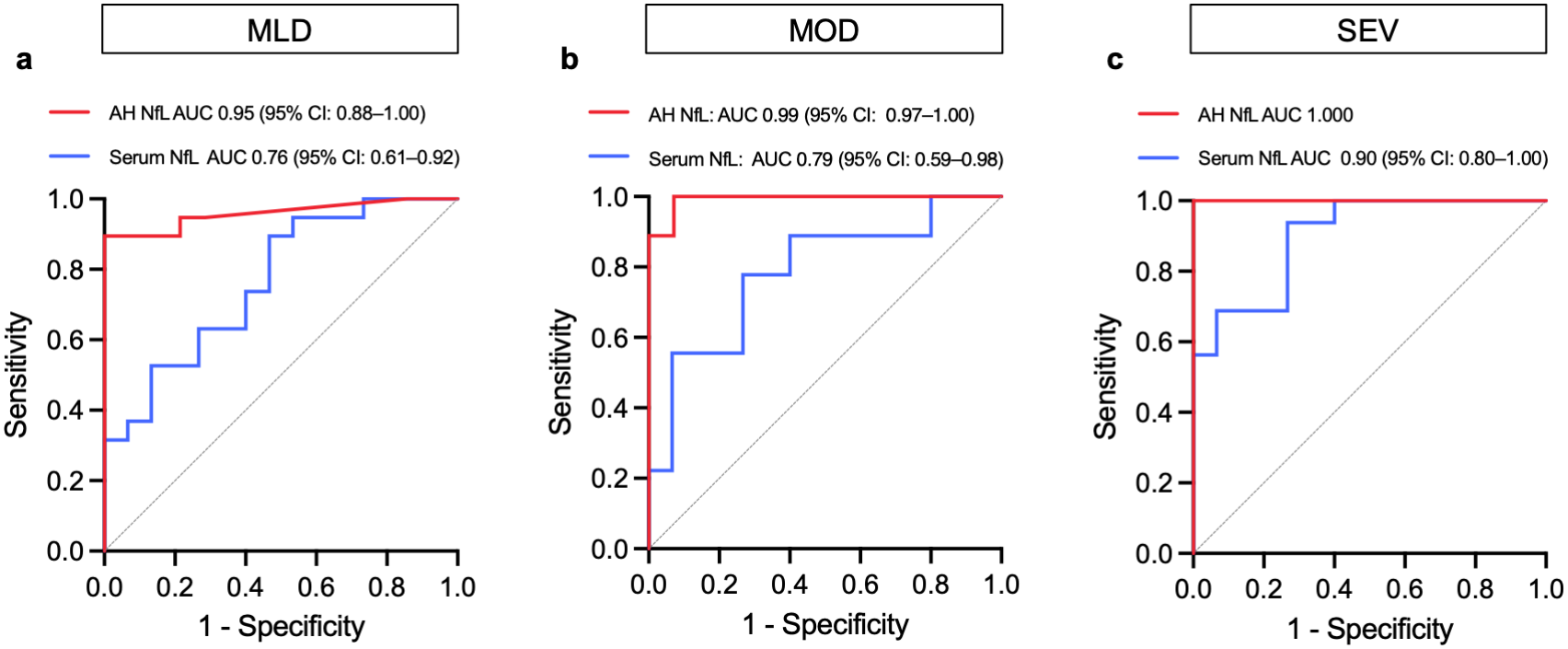
Diagnostic performance of AH and serum NfL across glaucoma disease stages a–c. Receiver operating characteristic (ROC) curves evaluating the ability of AH NfL (red) and serum NfL (blue) to discriminate glaucomatous eyes with mild (a, MLD), moderate (b, MOD), and severe (c, SEV) histological optic nerve damage from age-matched normal controls. AH NfL demonstrated consistently excellent diagnostic accuracy across all disease stages, increasing from an area under the curve (AUC) of 0.95 (95% CI: 0.88 - 1.00, *P* < 0.0001) in MLD glaucoma to 0.99 (95% CI: 0.97 - 1.00, *P* < 0.0001) in MOD and 1.00 (*P* < 0.0001) in SEV glaucoma. Serum NfL showed progressively higher diagnostic performance with advancing disease severity, with AUCs of 0.76 (95% CI: 0.60 - 0.93, *P* = 0.0093), 0.79 (95% CI: 0.58 - 0.99, *P* = 0.0235), and 0.90 (95% CI: 0.80–1.00; *P* = 0.0002) in MLD, MOD, and SEV glaucoma, respectively. Diagonal dashed lines indicate the line of no discrimination (AUC = 0.50). AUC standard errors and 95% CIs were estimated using DeLong’s non-parametric method, and two-sided P values test the null hypothesis that AUC = 0.50. Exact P values are reported; values below 0.0001 are shown as *P* < 0.0001. Sample sizes (one eye per animal): normal controls, n = 14 AH and 15 serum; MLD, n = 19 AH and serum; MOD, n = 9 AH and serum; SEV, n = 16 AH and serum.

**Table 4.** Stage-stratified diagnostic discrimination of biofluid NfL and in vivo clinical metrics across histological stages of primary glaucoma. ROC-AUCs with 95% CIs estimated using DeLong’s non-parametric method and two-sided Mann-Whitney U test *P* values against the null hypothesis (AUC = 0.50); values below 0.0001 are reported as < 0.0001. Histological glaucoma stages were defined by masked optic nerve grading: mild (MLD, <10% degenerating axons), moderate (MOD, 10% to <50% degenerating axons), and severe (SEV, ≥50% degenerating axons). Sample sizes (one eye per animal): AH NfL: MLD n = 19, MOD n = 9, SEV n = 16 and Normal n = 14; Serum NfL, IOP metrics, OCT RNFL thickness, and optic nerve axon count: MLD n = 19, MOD n = 9, SEV n = 16 and Normal n = 15; VEP parameters: MLD n = 16, MOD n = 9, SEV n = 12 vs. Normal n = 11. AH, aqueous humor; AUC, area under the receiver operating characteristic curve; CI, confidence interval; IOP, intraocular pressure; OCT, optical coherence tomography; RNFL, retinal nerve fiber layer; VEP, visual evoked potential.

| **Parameter** | **MLD** |  | **MOD** |  | **SEV** |  |
|  | **AUC (95% CI)** | ***P* value** | **AUC (95% CI)** | ***P* value** | **AUC (95% CI)** | ***P* value** |
|---|---|---|---|---|---|---|
| AH NfL (pg/mL) | 0.95 (0.88–1.00) | <0.0001 | 0.99 (0.97–1.00) | <0.0001 | 1.00 (1.00–1.00) | <0.0001 |
| Serum NfL (pg/mL) | 0.76 (0.60–0.93) | 0.0093 | 0.79 (0.58–0.99) | 0.0235 | 0.90 (0.80–1.00) | 0.0002 |
| Single pre-sampling IOP (mmHg) | 0.50 (0.29–0.71) | 1.0000 | 0.80 (0.56–1.00) | 0.0169 | 0.95 (0.89–1.00) | <0.0001 |
| 4-week mean IOP (mmHg) | 0.85 (0.70–1.00) | 0.0005 | 0.91 (0.75–1.00) | 0.0010 | 0.92 (0.82–1.00) | <0.0001 |
| 4-week maximal IOP (mmHg) | 0.91 (0.81–1.00) | <0.0001 | 0.91 (0.74–1.00) | 0.0010 | 0.94 (0.84–1.00) | <0.0001 |
| OCT RNFL thickness (µm) | 0.36 (0.16–0.55) | 0.1594 | 0.89 (0.71–1.00) | 0.0019 | 1.00 (1.00–1.00) | <0.0001 |
| VEP P2 amplitude (µV) | 0.65 (0.43–0.86) | 0.2083 | 0.68 (0.41–0.94) | 0.1965 | 0.89 (0.74–1.00) | 0.0015 |
| VEP P2 latency (ms) | 0.40 (0.17–0.64) | 0.4155 | 0.44 (0.14–0.75) | 0.7040 | 0.58 (0.33–0.83) | 0.5588 |
| Optic nerve axon count | 0.59 (0.40–0.79) | 0.3671 | 1.00 (1.00–1.00) | <0.0001 | 1.00 (1.00–1.00) | <0.0001 |

### Degraded NfL localizes specifically to glaucomatous retina and optic nerve

To spatially map active axonal degeneration within ocular tissues and assess whether degenerating RGC axons represent a biological source of NfL, we performed immunofluorescence analysis utilizing the DegenoTag NfL antibody, which specifically targets epitopes exposed during neurofilament degradation^28,29^. Positive immunoreactivity for the degraded NfL was detected exclusively in glaucomatous eyes, localizing to the RNFL (Fig. 5a) and orbital optic nerve (Fig. 5d), supporting ongoing cytoskeletal breakdown within degenerating RGC axons. In contrast, age-matched normal control eyes showed no detectable immunoreactivity in the corresponding retinal or optic nerve regions (Fig. 5b, e), and no signal was observed in glaucomatous sections incubated with mouse IgG negative control (Fig. 5c, f). Furthermore, no detectable immunoreactivity was observed in the anterior segment tissues of either normal or glaucomatous cats. Together, this spatial and histological evidence of degraded NfL in glaucomatous tissues corroborates structural compromise of RGC axons as a direct biological source of NfL detected in biofluids in glaucoma.

**Figure 5.**
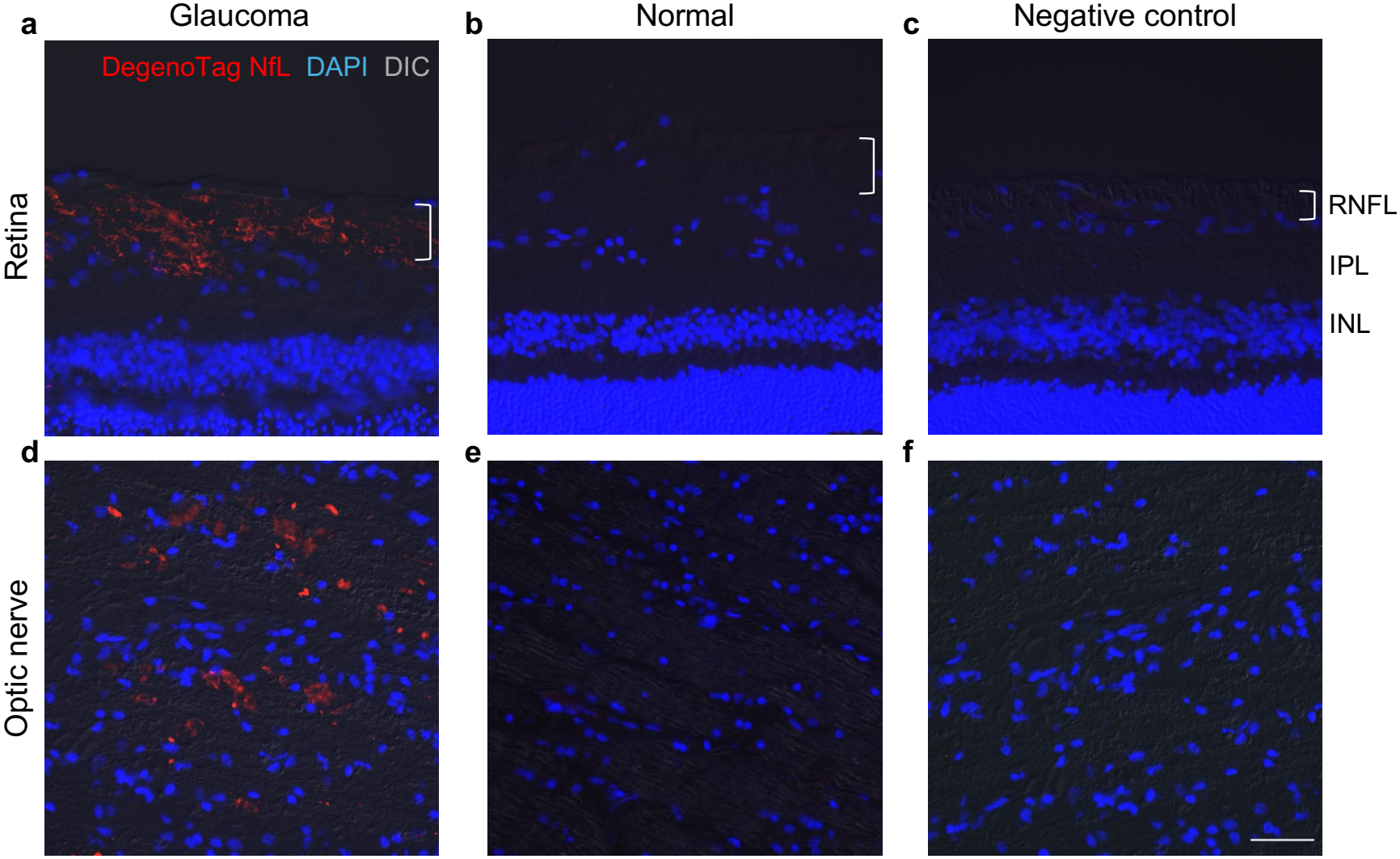
Localization of degraded NfL in glaucomatous ocular tissues a–c. Representative photomicrographs of retinal cross-sections from glaucomatous (a, c) and age-matched normal control (b) cats immunolabeled with the DegenoTag anti-degraded NfL antibody (red; a, b) or a mouse IgG negative control (c), counterstained with DAPI (blue) and merged with differential interference contrast (DIC) imaging. **d–f** Longitudinal orbital optic nerve sections from glaucomatous (d, f) and age-matched normal control (e) cats immunolabeled with DegenoTag anti-degraded NfL (d, e) or mouse IgG negative control (f). Positive degraded-NfL immunoreactivity was detected in the glaucomatous RNFL (a) and orbital optic nerve (d), with no detectable signal in normal controls (b, e) or mouse IgG negative controls (c, f). White brackets on the right side of a–c indicate the RNFL. Images are representative of glaucomatous cats (n = 3) and age-matched normal control cats (n = 3) examined. Scale bar (f; applies to all panels), 50 µm. RNFL, retinal nerve fiber layer; IPL, inner plexiform layer; INL, inner nuclear layer.

## Discussion

Leveraging a rich archive of data and biobanked samples from animals with a single form of spontaneous, early-onset primary glaucoma, the current study provides robust, direct experimental evidence supporting serum and AH NfL concentrations as biomarkers of neurodegeneration in glaucoma. The use of an inherited feline model, free from confounding ocular, neurological or systemic comorbidities and maintained under consistent experimental conditions, represents a major strength of this study. By integrating ultrasensitive NfL quantification with in vivo clinical metrics, histological measures of neurodegeneration, and tissue-level localization of neurofilament degradation, we demonstrate that biofluid NfL serves as a highly sensitive indicator of active RGC axonal injury, even prior to clinically detectable structural loss.

Consistent with prior human case-control studies in glaucoma^13–16,30,31^, AH NfL concentrations were markedly elevated in glaucomatous eyes compared with age-matched normal controls. Furthermore, AH NfL exhibited near-perfect diagnostic accuracy (AUC = 0.98) and a stronger inverse correlation with optic nerve axon count (*r* = −0.63) than serum NfL (*r* = −0.41). Notably, two converging lines of evidence confirm that this intraocular elevation reflects local release from injured RGC axons rather than passive leakage of circulating NfL across a compromised blood–aqueous barrier. First, paired AH-to-serum NfL ratios were approximately 80-fold higher in glaucomatous cats than in controls and exceeded 1.0 (a concentration gradient unattainable by passive diffusion from blood) in 36.4% (16/44) of glaucomatous eyes, compared with none of the normal control eyes (0/14). Second, DegenoTag immunolabeling localized degraded NfL exclusively to the glaucomatous retinal nerve fiber layer (RNFL) and orbital optic nerve, with no detectable signal in anterior segment tissues or in normal control eyes. Together with the strong positive correlation between AH NfL and 4-week maximal intraocular pressure (IOP) across all subjects (*rₛ* = 0.69) and within glaucomatous cats alone (*rₛ* = 0.48), mirroring recent observations in human glaucoma patients^16,31^, these findings confirm that RGC axonal breakdown driven by elevated IOP is the direct biological source of intraocular NfL elevation. Additionally, our data showed that intact ocular barriers maintain normal AH NfL near zero (below the assay lower limit of detection in 71.4% of controls), whereas serum carries a measurable physiological baseline derived from non-pathological central and peripheral nervous system turnover. As locally released NfL concentrates within the small intraocular volume rather than undergoing systemic dilution, even limited RGC axonal injury could produce a substantially stronger signal relative to background in AH than in blood.

Although AH NfL demonstrates superior diagnostic sensitivity and specificity, the requirement for anterior chamber paracentesis places inherent limitations on its utility as a routine clinical tool. While AH NfL may serve as an opportunistic diagnostic readout when collected concomitantly with routine intraocular procedures, such as cataract surgery, or during glaucoma surgery, AH biomarkers do not lend themselves to longitudinal monitoring due to their relative invasiveness. A blood-based circulating biomarker therefore offers substantially greater clinical utility. Unlike the consistently elevated AH NfL concentrations reported across studies and species, published data regarding serum NfL concentrations in human glaucoma cohorts have yielded equivocal results. While one case-control study reported elevated serum NfL in association with RNFL thinning in glaucoma patients^15^, a more recent case-control investigation across mixed glaucoma etiologies found no significant elevation in serum NfL after adjusting for systemic confounders including age, body mass index and cognitive status^16^, estimating that a two-fold increase in AH NfL concentration corresponded to only a 4% increase in serum NfL, suggesting a limited ocular contribution to the systemic circulation in humans. The robust systemic NfL elevation observed in our glaucomatous feline cohort helps reconcile these conflicting human data through several key factors. First, this inherited, early-onset form of glaucoma typically manifests as a bilateral, symmetric disease, which likely generates a higher cumulative systemic NfL load compared to asymmetric or unilateral disease presentations more typical of human glaucoma patient cohorts. This greater neurodegenerative burden, in a species with much smaller body mass and circulating blood volume, likely contributes to stronger associations in cats than in humans with glaucoma^32,33^. Second, most human glaucoma patients receive medical or surgical therapy to lower IOP that likely blunts active axonal injury and attenuates the circulating NfL signal, whereas all cats in the present cohort were untreated. Third, the high prevalence of subclinical cognitive impairment, age-related central nervous system decline, and undiagnosed systemic comorbidities (e.g., renal or cardiovascular diseases^34,35^) in the older human populations studied to date introduces significant background noise that can easily obscure detection of disease associations between glaucoma and circulating NfL^17^. By utilizing an isolated, single-etiology animal model entirely free from ocular and systemic confounders, with precise age-matching of relatively young adult animals to limit age-related confounds, the current study established proof-of-concept that glaucomatous RGC degeneration alone is sufficient to elevate circulating NfL levels. This observation aligns with previous experimental studies demonstrating that isolated optic nerve injuries, including traumatic optic neuropathy in pigs^36^ and optic nerve crush in mice^37^, are sufficient to elevate circulating NfL levels. Similarly, clinical studies of human ischemic, inflammatory, and hereditary mitochondrial optic neuropathies demonstrated that circulating NfL reflects axonal injury and can aid in distinguishing etiologies and predicting visual outcomes^38,39^. Furthermore, the moderate relationship between AH and serum NfL in our feline model (r = 0.54) closely parallels recent human validation data across ocular and blood compartments (r = 0.50)^40^, reinforcing the biological plausibility of circulating NfL as a systemic proxy for intraocular neurodegeneration.

Crucially for clinical translation, combining serum NfL with a single awake pre-sampling IOP measurement substantially bridged the diagnostic gap between blood and AH. In multivariable Firth penalized logistic regression, serum NfL combined with single pre-sampling IOP achieved strong discrimination (AUC = 0.90), significantly outperforming serum NfL alone (AUC = 0.82), single pre-sampling IOP alone (AUC = 0.73), and the conventional clinical pairing of OCT RNFL thickness plus single pre-sampling IOP (AUC = 0.72), while reaching diagnostic accuracy statistically comparable to AH NfL. This synergy reflects complementary pathophysiological information: a single tonometry reading captures instantaneous mechanical stress, whose standalone diagnostic utility is constrained by pronounced diurnal and day-to-day IOP fluctuations, whereas circulating NfL integrates ongoing axonal degeneration over time. Although combining serum NfL with retinal OCT outperformed either metric alone in stratifying disease activity in early multiple sclerosis^41^, adding OCT RNFL thickness to the serum NfL and pre-sampling IOP model yielded negligible incremental benefit (AUC = 0.91), likely because RNFL thinning is both insensitive to early subclinical disease, in which IOP elevation and NfL release precede measurable tissue loss, and largely redundant with the advanced axonal degeneration already reflected by NfL.

One of the most compelling findings of this study was the high diagnostic sensitivity of biofluid NfL in early glaucoma. Even in eyes classified histologically as mild, exhibiting less than 10% detectable axonal degeneration (a threshold that would remain asymptomatic and clinically occult), both AH and serum NfL were significantly elevated, yielding ROC AUCs of 0.95 and 0.76, respectively. At this incipient stage, single pre-sampling IOP, OCT RNFL thickness, VEP parameters, and even quantitative histological optic nerve axon counts failed to distinguish glaucomatous eyes from normal controls. This high sensitivity in eyes with minimal cumulative tissue loss indicates that biofluid NfL primarily indexes active, ongoing neuroaxonal injury rather than static, historical structural damage. This distinction reconciles seemingly paradoxical observations in human glaucoma studies^42^, including reports of a positive association between AH NfL and RNFL thickness. Those authors proposed a "floor effect" in advanced glaucoma^43^, wherein extensive prior RGC loss leaves fewer surviving cells available to release NfL during ongoing mechanical stress^44^. Furthermore, our findings are supported by previous proteomic profiling of human AH samples, which demonstrated that NfL levels correlate significantly with elevated IOP, but not with cumulative structural metrics such as optic nerve head cup-to-disc ratios^31^. Taken together, these data indicate that biofluid NfL levels accurately reflect active, ongoing axonal injury and may naturally attenuate in end-stage disease. The untreated young cats in our cohort experienced persistent ocular hypertension with ongoing degeneration of remaining axons, explaining why AH NfL continued to rise monotonically through the severe stage (AUC = 1.00).

This sensitivity to active, ongoing axonal injury positions biofluid NfL as a highly valuable surrogate endpoint for longitudinal disease monitoring and future neuroprotective clinical trials. Currently, evaluating the efficacy of novel neuroprotective agents requires years of follow-up using standard structural and functional metrics^45^. By reflecting real-time axonal injury, temporal changes in biofluid NfL concentrations could enable a substantially more rapid and precise assessment of treatment responses compared with standard *in vivo* imaging modalities. We further validated this biological relevance through significant correlations between NfL and established in vivo clinical metrics, specifically observing an inverse correlation with OCT RNFL thickness across both fluids, a negative correlation between serum NfL and VEP P2 amplitude across the cohort, and a positive correlation with VEP P2 latency within the glaucomatous cohort, reflecting structural axonal loss, reduced numbers of functional axons and compromised neural conduction speed, respectively.

The moderate correlation observed between NfL and optic nerve axon counts underscores both known inter-individual variability in optic nerve axon numbers^46,47^, even in normal animals, and the distinction between active injury rate and cumulative structural loss, highlighting the limitations of relying on a single biomarker to stage lifelong disease severity. Given the multifactorial pathogenesis of glaucomatous neurodegeneration, future investigations should explore a multi-marker approach, for example integrating NfL with markers of glial activation such as glial fibrillary acidic protein (GFAP) or neuroinflammation^48^, to capture the broader spectrum of glaucomatous pathophysiology.

Notably, our findings - alongside emerging clinical and experimental reports^15,16,31,37,40^ - indicate that glaucoma-induced systemic NfL release could represent a significant confounding factor in the evaluation of other neurodegenerative diseases. As glaucoma is a highly prevalent disease in older adult populations and frequently remains asymptomatic and undiagnosed in early stages, patients with undiagnosed glaucoma who participate in clinical studies utilizing circulating NfL as a biomarker for conditions such as Alzheimer’s disease^11^, multiple sclerosis^12^, or frontotemporal dementia^49^ could present with elevated baseline NfL concentrations related to their optic neuropathy. Failing to account for ocular status could distort baseline risk stratification^50^, confound monitoring of treatment response, or contribute to false-positive neurological classification, underscoring the value of basic ophthalmic screening or ocular covariate adjustment in systemic neurodegenerative biomarker cohorts.

Several limitations of this study should be acknowledged. First, the current study is inherently limited by its cross-sectional design, a constraint shared by the majority of published human clinical studies. Although our findings robustly support the utility of AH and serum NfL concentrations as biomarkers for glaucomatous neurodegeneration, these measurements represent snapshot concentrations at a specific time of sample collection. Furthermore, the precise clearance rate and half-life kinetics of NfL in the aqueous humor remain to be established, whereas the half-life of NfL in CSF is estimated to be approximately three months^51^. Prospective longitudinal and interventional investigations will be critical to elucidate the temporal dynamics of NfL release and to assess the specific decay rates of AH and serum NfL levels following successful pharmacological or surgical IOP-lowering interventions^52^. Second, both AH and circulating samples were collected from animals that were bilaterally affected by a single, relatively symmetric, inherited form of primary early-onset glaucoma. As discussed, the bilateral nature of the disease in this model likely generates a higher cumulative systemic NfL load upon axonal damage compared with the unilateral or asymmetric glaucoma frequently observed in human patients. Moreover, previous studies suggest that AH NfL varies across human glaucoma subtypes, with higher concentrations reported in pseudoexfoliation glaucoma than in primary open-angle glaucoma^14^, whereas normal-tension glaucoma showed modest elevation over controls when measured with a less sensitive assay^30^. Thus, future studies addressing different glaucoma etiologies will be necessary to fully refine our understanding of NfL dynamics across the entire clinical spectrum of the disease.

Taken together, using an extensively phenotyped large-animal model of spontaneous primary glaucoma free of systemic and neurological comorbidities, this study provides direct experimental evidence that AH and serum NfL are sensitive, biologically validated indicators of active RGC axonal injury capable of identifying incipient glaucomatous neurodegeneration prior to detection by standard *in vivo* clinical diagnostic measures. Our controlled experimental paradigm demonstrates that glaucomatous optic neuropathy alone is sufficient to produce measurable elevations in circulating NfL. This finding underscores the critical need to account for glaucoma as a potential confounder in the broader evaluation and diagnosis of neurodegenerative diseases. Integrated with conventional clinical assessments, biofluid NfL profiling holds strong translational potential as a dynamic surrogate endpoint for neuroprotective clinical trials and as a valuable tool for advancing precision glaucoma management.

## Methods

### Study Cohort

Biobanked biological specimens and *in vivo* clinical data had been obtained and archived previously from glaucomatous and age-matched normal cats. The study cohort consisted of 44 cats with a single form of spontaneous, inherited primary congenital glaucoma due to a genetic mutation in *LTBP2* (24 females, 20 males; median age, 1.2 years; interquartile range [IQR], 1.1– 1.3 years) and 15 normal cats with no ocular abnormalities (6 females, 9 males; median age, 1.2 years; IQR, 1.1–2.2 years), ranging in age from 1 to 4 years overall. Neither age (two-sided Mann–Whitney U test, *P* = 0.34) nor sex distribution (two-sided Fisher’s exact test, *P* = 0.38) differed significantly between groups. All cats were untreated and had received no topical or systemic ocular hypotensive or neuroprotective therapy prior to sampling. Animals were housed under controlled environmental conditions on a 12-h light / 12-h dark cycle. For all animals, in vivo OCT imaging and venous blood collection for serum were performed immediately prior to euthanasia on the same day under the same ketamine–xylazine anesthetic session. Cats were then humanely euthanized by intravenous pentobarbital overdose under deep anesthesia, and AH and ocular tissues were collected immediately post-euthanasia. All animal care and procedures complied with the Association for Research in Vision and Ophthalmology (ARVO) Statement for the Use of Animals in Ophthalmic and Vision Research and the Guide for the Care and Use of Laboratory Animals (National Academies Press), and were conducted in accordance with protocols approved by the Institutional Animal Care and Use Committee at the University of Wisconsin - Madison.

### Neurofilament light chain assay

Serum and AH samples were collected, aliquoted into 200-μL volumes in Protein LoBind tubes (Eppendorf), immediately frozen following collection as previously described^53^, and then stored at −80°C for up to 5 years prior to analysis, within a timeframe supported by the robust stability of NfL at this temperature^54,55^. All circulating NfL analyses were performed on serum, comprising 44 glaucomatous and 15 normal control cats, alongside AH samples from 44 glaucomatous and 14 normal control cats (one eye per cat). NfL concentrations were quantified using an ultrasensitive Single Molecule Array (Simoa)^56^ NF-light Advantage PLUS reagent kit (catalog no. 104364) on a fully automated Simoa HD-X Analyzer (Quanterix, Billerica, MA, USA) at the Wisconsin Alzheimer’s Disease Research Center (University of Wisconsin-Madison). Cross-species reactivity and conservation of the circulating NfL epitope recognized by the Simoa NF-light assay antibodies have been validated previously in domestic cats^32^. Assay personnel were masked to phenotype and disease stage. All samples were assayed in duplicate following the manufacturer’s standard 4× onboard instrument dilution. The assay lower limit of detection (LLOD) was 0.062 pg/mL, and concentrations below the limit of detection were imputed as LLOD/√2 (0.044 pg/mL). Across study samples with quantifiable duplicates, the median intra-assay coefficient of variation (CV) was 4.2% (IQR, 1.7–7.6%) for serum and 4.4% (IQR, 2.1–7.9%) for AH. Assay precision across the two primary study plates (serum and AH) was monitored using two kit controls and one internal pooled control: across all control replicates, the mean intra-assay CV was 5.1 ± 2.8% (median, 4.1%; range, 2.6–8.8%), and inter-assay CVs were 3.7% and 5.6% for the two kit controls and 8.3% for the pooled control.

### Quantification of optic nerve axons

Optic nerve axons were quantified using resin embedded, p-phenylenediamine (PPD)-stained semi-thin sections and semi-automated image analysis methods as previously published and validated for use in normal and glaucomatous cats^47^. The degree of optic nerve damage was also evaluated on light microscopy by a masked observer and stratified based on the proportion of degenerating axons in semi-thin transverse sections of optic nerves as mild (MLD), moderate (MOD) or severe (SEV) optic nerve damage in sections that contained <10%, ≥10% but <50%, and ≥50% of histologically detectable degenerating axons, respectively.

### Intraocular pressure (IOP)

Tonometry was performed in awake, gently restrained cats, using a TonoVet rebound tonometer (Icare Finland Oy, Finland), as previously validated^57,58^. Three tonometer readings were averaged to yield a single value per eye at each timepoint. Single-timepoint awake IOP measurements obtained immediately prior to induction of anesthesia and biofluid sample collection (single pre-sampling IOP) were available for all cats. In addition, longitudinal 4-week mean and maximal (peak) IOP values were calculated from routine weekly tonometry measurements recorded over the 4-week period preceding sample collection. To minimize circadian variation, weekly IOP measurements were obtained between 08:00 and 10:00^59,60^. The single pre-sampling IOP measurement was excluded from the 4-week calculations, providing four weekly measurements per eye.

### Optical coherence tomography (OCT)

Retinal nerve fiber layer (RNFL) thickness was measured from circumpapillary OCT scans acquired immediately prior to euthanasia on the day of biofluid and tissue collection using a Heidelberg Spectralis HRA+OCT (Heidelberg Engineering, Germany) under ketamine-xylazine anesthesia as previously described^27,61^. RNFL thickness was measured using Heidelberg Eye Explorer software with manual segmentation corrections by a masked observer, and the value for each eye was obtained by averaging three high-quality OCT images.

### Visual evoked potentials (VEPs)

Visual evoked potentials (VEPs) were acquired within 4 weeks prior to sample collection and analyzed as a measure of optic nerve function using methods previously published^62^. Amplitude and implicit time (latency) of the P2 component of the VEP waveform derived from the eye from which the AH sample was collected were compared with serum and AH NfL concentrations.

### Immunofluorescence labeling

Archived 4% paraformaldehyde-fixed globes from 3 glaucomatous and 3 normal age-matched, young adult cats (1-2 years old) were used, and anterior and posterior segment tissues were dissected and processed for cryosections. The tissue cryosections were immunofluorescence (IF) labeled following standard procedures as previously described^63^. Briefly, the slides were blocked with 10% normal donkey serum in 0.01M PBS containing 0.2% Triton X-100 and incubated overnight at 4°C with a mouse monoclonal antibody against the Nf-L DegenoTag Peptide (1:1000, catalog no. MCA-1D44, RRID: AB_2923483; EnCor Biotechnology Inc., Gainesville, FL, USA)^28,29^. Sections were subsequently incubated for 1 h at room temperature with Alexa Fluor 568-conjugated donkey anti-mouse secondary antibody (1:500; catalog no. A10037; Life Technologies, Carlsbad, CA, USA) and counterstained with DAPI (4′,6-diamidino-2-phenylindole). Each slide was washed then mounted with an anti-fade aqueous mounting medium (ProLong Gold; Life Technologies). For each batch of IF experiments, negative controls were included by substituting primary antibodies with a mouse IgG isotype control (1:1000, catalog no. NBP1-97019; Novus Biologicals, Littleton, CO, USA). Mounted slides were examined and imaged using a Zeiss Axio Imager.Z2 microscope (Carl Zeiss AG, Oberkochen, Germany) with a 20× objective lens and consistent image capture settings across slides and experimental batches.

### Statistical analysis

To appropriately account for intra-subject inter-eye correlation and potential inter-eye disease asymmetry, all analyses were conducted on a per-cat basis (one eye per animal). One eye per cat was randomly selected for AH sample analyses, and all corresponding ocular parameters including IOP, OCT RNFL thickness, VEP metrics, and histological optic nerve axon count and grading, were retrieved from that same eye. All statistical analyses were performed using GraphPad Prism (version 11.1.0; GraphPad Software, San Diego, CA, USA) and R (version 4.5.2), including the logistf package (version 1.26.1) and pROC (version 1.19)^64^. Data normality was assessed using the Shapiro-Wilk and Kolmogorov-Smirnov tests, and biofluid NfL concentrations were log_10_-transformed prior to parametric analyses. Pairwise comparisons between groups were performed using an unpaired two-sided Student’s t-test, Welch’s t-test, or Mann-Whitney *U* test, as appropriate based on data distribution and variance. Multi-group comparisons across histological disease stages (normal, MLD, MOD, and SEV) were evaluated using one-way analysis of variance (ANOVA) with Holm–Šídák post hoc multiple comparisons testing, or the Kruskal–Wallis test for non-normally distributed variables. Categorical proportions were compared between groups using Fisher’s exact test. Associations between variables were evaluated using two-sided Pearson’s or Spearman’s rank correlation, as appropriate based on data distribution and normality. ROC curve analyses were performed to evaluate the diagnostic discrimination of individual parameters (AH NfL, serum NfL, IOP metrics, RNFL thickness, VEPs, and histological axon count) and combined multivariable models. As complete or quasi-complete separation can occur with highly discriminatory biomarkers, multivariable diagnostic models were constructed using Firth’s penalized logistic regression^65^, and ROC curves were generated from the model-derived predicted probabilities. Areas under the ROC curves (ROC-AUCs) with 95% CIs were estimated using DeLong’s non-parametric method and statistical significance was evaluated using two-sided Mann-Whitney U tests. Comparisons of ROC-AUCs between individual parameters and multivariable models were performed using DeLong’s test. For all analyses, *P*-value < 0.05 was considered statistically significant.

## Acknowledgements

The authors thank the Wisconsin Alzheimer’s Disease Research Center Fluid Biomarker Laboratory staff for technical assistance with Simoa NfL assays, and the University of Wisconsin–Madison Translational Research Initiatives in Pathology Laboratory (TRIPath / TRIP Core Facility, RRID: SCR_028868), supported by the UW Department of Pathology and Laboratory Medicine, UWCCC (P30 CA014520), UW OVCR/WARF, and NIH (S10 OD038136, S10 OD023526), for histology services. This study was supported in part by NIH grants R01 EY027396, R21 EY034373, P30 EY016665, P30 AG062715, T35OD011078 and S10 OD026957; BrightFocus Foundation (G2016129 and G2023003F); Knights Templar Eye Foundation; Albert E. and Florence Koch Endowed Ophthalmology Research Fund, and an unrestricted award to the UW-Madison Department of Ophthalmology and Visual Sciences from Research to Prevent Blindness.

## Author Contributions

Conceptualization (KO, GJM), Data curation (KO, GAA, JAK), Formal analysis (KO, JAK), Funding acquisition (KO, GJM, GAA), Investigation (KO, GAA, JAK, OT, VM, AR, AL, AY, JL, RW), Methodology (KO, GJM, RW), Supervision (GJM, HZ), Visualization (KO), Writing – original draft (KO, GAA), and Writing – review & editing (GJM, JAK, RW, HZ).

## Data availability

All processed quantitative data supporting the findings of this study are provided in the article, Supplementary Information, and Source Data file. Source data are provided with this paper.

## Code availability

All statistical analyses were performed using standard functions and publicly available packages in GraphPad Prism (version 11.1.0) and R (version 4.5.2) including the logistf package (version 1.26.1) and pROC (version 1.19). No custom algorithms or software were developed for this study; analysis scripts using R packages are available upon request.

