## Supplementary Figure 1 for "Neurofilament light chain as a biomarker for neurodegeneration in glaucoma"

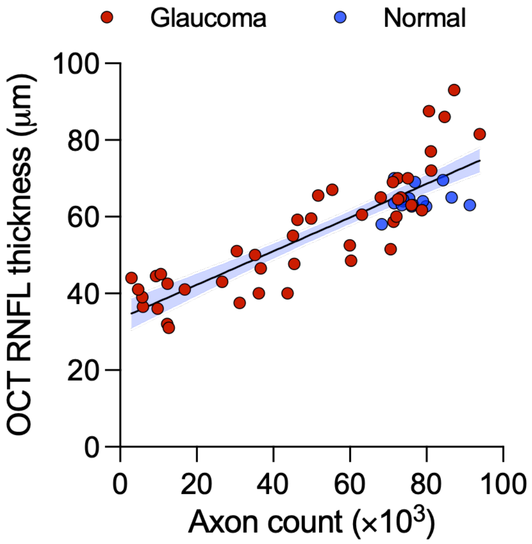


**Supplementary Figure 1 | Robust correlation between *in vivo* OCT RNFL thickness and *ex vivo* optic nerve axon counts**

Scatter plot demonstrating a strong positive linear correlation between *in vivo* optical coherence tomography (OCT)-derived retinal nerve fiber layer (RNFL) thickness and *ex vivo* histological optic nerve axon counts across the study cohort ($n = 59$ eyes: 44 glaucomatous [red] and 15 age-matched normal controls [blue circles]; two-sided Pearson’s $r = 0.86$, $R^2 = 0.74$, $P < 0.0001$). The solid black line indicates the linear regression fit, and the blue shaded region depicts the 95% confidence interval. Each data point represents an individual cat (one eye per animal).
